# Sphingosine-1-Phosphate Receptor 2 Is Required for Renal Morphogenesis and Is Differentially Implicated in Cystic Kidney Disease

**DOI:** 10.64898/2026.12.25.776648

**Authors:** Hsien-Fu Chiu, Guan-Yi Tsai, Yu-Shan Huang, Chen-Wei Su, Rong-Ze Hu, Wei-Leng Chen, Mei-Jen Chen, Chih-Wei Chou, Yi-Wen Liu

## Abstract

**Background:** Sphingosine-1-phosphate receptor 2 (S1PR2) regulates diverse cellular processes, but its role in renal morphogenesis and cystic kidney disease remains poorly understood. We investigated the developmental requirement for S1PR2, the pathological consequences of its deficiency, and its potential involvement in autosomal dominant polycystic kidney disease (ADPKD).

**Methods:** Genetic and pharmacological loss-of-function approaches, cross-species rescue experiments, and cellular and molecular analyses were performed using the zebrafish pronephros. S1pr2 protein expression was examined in a zebrafish model of ADPKD, whereas alterations in the expression of S1PR2 and genes involved in sphingosine-1-phosphate (S1P) metabolism and associated signaling were investigated using publicly available transcriptomic datasets from a mouse ADPKD model and human ADPKD kidneys. The effect of S1pr2 inhibition on *pkd2*-associated glomerular cystogenesis was evaluated in zebrafish.

**Results:** Disruption of sphingosine kinase, Spns2, or S1pr2 function induced renal cystogenesis. Renal angiogenic abnormalities associated with S1pr2 deficiency could not be attributed solely to the absence of blood flow. Human and mouse S1PR2 rescued the glomerular phenotype in S1pr2-deficient zebrafish, supporting functional conservation. S1pr2 deficiency resulted in tubular tortuosity, aberrant ciliary morphology, increased myeloid cell infiltration, reduced tubular cell proliferation, and diminished apical accumulation of Yes-associated protein (YAP), with certain pathological features reminiscent of nephronophthisis. S1pr2 protein abundance was increased in the zebrafish ADPKD model, whereas transcriptomic analyses revealed upregulation of *S1pr2*, *Spns2* and *Sphk1* in association with cystic severity in the mouse ADPKD model; and consistent *SPHK1* upregulation but variable *S1PR2* expression in human ADPKD. Neither genetic nor pharmacological inhibition of S1pr2 alleviated the *pkd2*-associated glomerular phenotype.

**Conclusions:** Our findings identify a conserved developmental requirement for S1PR2 in renal morphogenesis and reveal distinct pathological characteristics of S1PR2 deficiency-associated cystogenesis. The contrasting alterations in S1PR2 across models of cystic kidney disease highlight its potential context-dependent significance in renal epithelial homeostasis and disease pathogenesis.

## INTRODUCTION

Sphingosine 1 phosphate (S1P) is a bioactive sphingolipid metabolite that regulates a diversity of physiologic processes.^1^ Intracellular S1P (iS1P) can be generated by the phosphorylation of sphingosine by sphingosine kinase (SPHK), and exported from cells through cell-specific transporters such as ATP-binding Cassette Transporter C1 (ABCC1), Sphingolipid Transporter 2 (SPNS2) or Major Facilitator Superfamily Domain Containing 2B (MFSD2B). Extracellular S1P (eS1P) is a ligand for five G protein-coupled receptors, S1P receptor 1 to 5 (S1PR1 to S1PR5); that mediate a downstream signaling cascade leading to cell survival, migration, inflammation and angiogenesis. Differential eS1P and iS1P signaling in renal cells is known to be associated with kidney diseases including acute kidney injury, IgA nephropathy, diabetic kidney disease, steroid-resistant nephrotic syndrome, radiation-induced kidney injury and lupus nephritis.^2^ However, whether S1P signaling is involved in cystic kidney diseases remains unclear. Dramatic mRNA overexpression of sphingosine kinase 1 (*Sphk1*) gene, associated with increased intracellular levels of sphingosine as well S1P, is found in the juvenile cystic kidney (*jck*) mouse model of nephronopthisis, a form of kidney cyst disease^3^. Nevertheless, a knockdown of *Sphk1* in the *jck* mice exacerbates kidney cystogenesis, implicating that the *Sphk1* overexpression and increased S1P levels in the *jck* mice might be a compensation mechanism rather than a contributing factor for the perturbed signaling during kidney cystogenesis. On the other hand, increased intracellular S1P accumulation through inhibition of S1P lyase has no effect on the progression of kidney cystogenesis. These results implicate that genes involved in S1P metabolism and signaling may function as modifiers of kidney cystogenesis, but significant gaps remain in our knowledge.

Cystic kidney diseases encompass a group of common and rare genetic disorders characterized by the formation of fluid-filled sacs in the kidneys, leading to impaired kidney function. Polycystic kidney disease (PKD) is a common genetic renal cystic disorder accounting for 5-10% of end stage renal disease globally. In terms of the patterns of inheritance, autosomal dominant PKD (ADPKD) is adult onset whereas autosomal recessive PKD (ARPKD) is pediatric or perinatal onset. Most ADPKD and ARPKD patients have mutations of ciliary proteins: polycystin 1 (PC1) and polycystin 2 (PC2) in ADPKD, whereas fibrocystin (PKHD1) and DZIP1L in ARPKD.^4^ The impairment of ciliary functions of PKD-associated proteins in the renal epithelium is considered to cause cystogenesis. On the other hand, the distinct phenotype of cystic kidney epithelia is shared within a group of rare genetic diseases including Bardet-Biedl syndrome, Senior-Loken syndrome, Joubert syndrome, Meckel-Gruber syndrome and nephronophthisis; which are known to be caused by recessive mutations of a variety of ciliary proteins.^5^ How the proteins associated with common and rare cystic kidney diseases work in concert to regulate epithelia morphology, and so prevent cystogenesis in the healthy kidney, remains to be investigated.

Interestingly, kidneys from mice treated with selective inhibitor against S1PR2 show increased mRNA and protein expressions of *Sphk1* gene^6^. Consistently, both knockdown and knockout of *S1pr2* gene in mice lead to significantly increased mRNA and protein levels of *Sphk1* gene, suggesting that a loss of S1PR2 function is associated with increasing levels of SPHK1; which might also cause elevated intracellular amounts of S1P. On the other hand, the treatment of S1PR2-specific antagonist JTE-013 attenuates the disease severity in models of IgA nephropathy and renal ischemia reperfusion injury.^6,7^ In the context of experimental diabetic nephropathy models, S1PR2 is upregulated in mesengial cells, leading to an ERK-MAPK dependent activation of fibronectin accumulation which marks the progression of diabetic nephropathy^8^. Berberine, an antagonist against both SPHK1 and S1PR2, attenuates the disease progression of diabetic nephropathy.^9^ Consistently, S1PR2 antagonism prevents renal phenotypes in STZ-injected diabetic rats.^10^ On the other hand, SID46371153, an agonist targeting S1PR2, exacerbates renal ischemia reperfusion injury in proximal tubules.^6^ These studies suggest that aberrantly activated S1PR2 activity is a hallmark of multiple renal pathological conditions. However, the functional role of S1PR2 in the kidney development and physiology is far from elucidated. In humans, the S1PR2 protein is predominantly localized to the kidney tubular epithelium, with minimal expression in glomeruli across various kidney samples **(Figure S1A)**. Notably, S1PR2 is highly expressed in renal cell carcinoma **(Figure S1B)**, suggesting a potential role in abnormal renal cell proliferation. Consistent with this, the mRNA expression of S1PR2 is identified as an unfavorable prognostic marker in renal cancer (https://www.proteinatlas.org/ENSG00000267534-S1PR2/pathology/renal+cancer). In zebrafish, the *s1pr2* mRNA expression is found to be enriched in the developing kidney.^11^ Nevertheless, the kidney phenotype resulted from a deficiency of S1PR2 is not yet reported in any experimental animal model.

The zebrafish pronephros offers an attractive model for studying cystogenesis at the cellular level. The pronephros in zebrafish is a relevant kidney that mimics mammalian kidneys in terms of gene expressions and maintaining osmotic homeostasis.^12^ The functional unit of the pronephros is termed the nephron which is composed of two tubules connecting to a fused glomerulus. The zebrafish pronephros has been successfully utilized to model ADPKD by the genetic knockout or knockdown of *pkd1* and *pkd2*, homologs of mammalian PC1 and PC2.^13,14^ Moreover, phenotype-based forward genetics in zebrafish has been used for identifying candidate genes involved in human cystic kidney disease.^15^ The MO-mediated knockdown in zebrafish has also been used to verify the contribution of human *INPP5E*, *NPHP1* and *ADAMTS9* mutations to the etiology of Joubert syndrome, Bardet-Biedl syndrome and nephronophthisis respectively.^14,16,17^ Out of the 82 genes associated with cystic kidney diseases and ciliopathies as reviewed by McConnachie et al^5^, homologues for 99% of these genes can be found in zebrafish^18^, suggesting a high molecular conservatism.

Despite the established roles of S1P–S1PR2 signaling in cardiovascular morphogenesis and vascular homeostasis, its developmental and pathological significance in the kidney remains poorly understood. In this study, we employed the zebrafish pronephros as an experimental model to investigate the requirement for the Sphk–S1P–Spns2–S1pr2 axis in renal morphogenesis and to characterize the cellular and molecular abnormalities associated with S1pr2 deficiency. We further examined the functional conservation of S1PR2 across vertebrates and explored its potential involvement in ADPKD through experimental models and analysis of human transcriptomic datasets. Our findings reveal a conserved role for S1PR2 in renal morphogenesis and demonstrate that S1pr2 deficiency induces renal cystogenesis exhibiting certain pathological features reminiscent of nephronophthisis. Furthermore, the contrasting alterations in S1PR2 expression and function in distinct models of renal cystogenesis highlight the potential context-dependent significance of S1PR2 in renal tubular homeostasis and cystic kidney disease.

## METHODS

### Zebrafish Husbandry, Transgenic Lines, and Mutant Lines

Zebrafish (*Danio rerio*) were maintained and embryos were obtained by natural spawning according to established procedures.^19^ Embryos were staged according to time after fertilization and analyzed between 2 and 5 days postfertilization (dpf).^20^ The *Tg(fli1:EGFP)^y^*^1^ line, which labels vascular endothelial cells, was obtained from the Zebrafish International Resource Center (ZIRC, Eugene, OR). The *Tg(wt1b:GFP)^li^*^1^ line used to visualize the pronephric glomeruli and proximal tubules was a gift from Christoph Englert (Fritz-Lipmann Institute, Jena, Germany). The *s1pr2^m^*^93^ mutant line (formerly *miles apart*) carrying an R150H substitution in S1pr2 was obtained from ZIRC. Under standard conditions, homozygous *s1pr2^m^*^93^ mutant embryos are readily distinguishable by a distinct, fully penetrant phenotype characterized by cardiac bifida, an absence of blood circulation, and tail blisters.^11^ For assessment of S1pr2 localization in the proximal pronephros, the mutation was examined in the *Tg(wt1b:GFP)^li^*^1^ background. All experimental procedures on zebrafish were approved by the Institutional Animal Care and Use Committee of Tunghai University (IRB Approval NO. 110-050, 111-050, 112-040, 113-027) and carried out in accordance with the approved guidelines.

### Morpholino-Mediated Gene Knockdown

Antisense morpholino oligonucleotides (MOs) were microinjected into early zebrafish embryos using an oil-driven microinjector (Drummond), following previously described microinjection approaches.^21,22^ MOs were synthesized at Genetools, LLC. 2 mM stock solutions of MO were prepared by dissolving lyophilized MO powder in 1 × Danieau solution before further dilution into the required concentrations. A translation-blocking MO targeting *s1pr2* was used to reduce S1pr2 expression. MOs targeting *spns2*, *sphk1*, and *sphk2* were used to investigate the requirement for S1P transport and synthesis in pronephric development. A *pkd2* MO was used to generate a zebrafish model of autosomal dominant polycystic kidney disease (ADPKD), and a *tnnt2* MO was used to inhibit cardiac contraction and circulation. Embryos injected with a standard control MO (STD-MO) served as controls. The characteristic cardia bifida phenotype in *s1pr2*, *spns2* and *sphk2* morphants; cardiac and trunk defects in *sphk1* morphants; and the upward curvature of the body axis in *pkd2* morphants were used as phenotypic indicators of MO activity.

### Expression Plasmid Construction and Cross-Species Rescue Experiments

Expression constructs encoding human or mouse S1PR2 were generated by subcloning the respective S1PR2 coding sequences into the pCS2^+^ expression vector. Human S1PR2 cDNA (GenBank accession no. NM_004230.3) and mouse *S1pr2* cDNA (GenBank accession no. NM_010333.4) were obtained from commercially available ORF cDNA clones (pCMV3-S1PR2 and pCMV3-mS1PR2, respectively; Sino Biological). Both cDNA sequences were verified by sequencing before subcloning to generate pCS2^+^hS1PR2 and pCS2^+^mS1PR2. Sequence alignment confirmed that neither mammalian S1PR2 coding sequence contained the target sequence of the zebrafish *s1pr2* MO. To assess cross-species functional rescue, *Tg(wt1b:GFP)^li^*^1^ embryos were co-injected with STD-MO and empty pCS2^+^ vector, *s1pr2* MO and empty pCS2^+^ vector, *s1pr2* MO and pCS2^+^hS1PR2, or *s1pr2* MO and pCS2^+^mS1PR2. Plasmid DNA was injected at a dose of 50 pg per embryo in all four experimental groups. Glomerular morphology was evaluated at 2.5 dpf, and cardiac morphology was assessed at the same stage from lateral views.

### Pharmacologic Inhibition of S1pr2 Signaling

To inhibit S1pr2 signaling after the early period of cardiac morphogenesis, STD-MO-injected and *pkd2* MO-injected *Tg(wt1b:GFP)^li^*^1^ embryos were exposed to the S1PR2 antagonist JTE-013 (Tocris Bioscience) at a final concentration of 10 μM, selected on the basis of previously reported effects^23^, beginning at 1 dpf. JTE-013 was prepared as a 100 mM stock solution in DMSO and diluted in embryo medium to the working concentration. Vehicle-treated control embryos were exposed to embryo medium containing an equivalent concentration of DMSO (0.01%, v/v). Both JTE-013 and vehicle-containing media were renewed daily throughout the exposure period. Glomerular morphology was assessed at 2.5 dpf.

### 3β-Hydroxysteroid Dehydrogenase Activity Staining

Steroidogenic interrenal tissue was visualized in whole-mount embryos and larvae by histochemical detection of 3β-hydroxysteroid dehydrogenase (3β-Hsd) activity, as described previously.^24,25^ The assay uses dehydroepiandrosterone as a substrate and a tetrazolium-based chromogenic reaction to identify steroidogenic cells. In *Tg(fli1:EGFP)^y^*^1^ embryos, the histochemical signal was examined together with endothelial GFP fluorescence to assess glomerular angiogenesis and the spatial relationship between the pronephric kidney, interrenal tissue, and adjacent vasculature. In *s1pr2^m^*^93^ mutants and their siblings, interrenal staining served as an anatomical landmark for evaluating head kidney morphology at 5 dpf.

### Whole-Mount and Vibratome Section Immunofluorescence

Whole-mount immunofluorescence and immunofluorescence on transverse vibratome sections were performed using previously described approaches.^26,27^ Pronephric tubular epithelium was delineated by immunolabeling for Na⁺/K⁺-ATPase or by GFP fluorescence in *Tg(wt1b:GFP)^li^*^1^ embryos. Antibodies against acetylated α-tubulin were used to visualize pronephric cilia and ciliary tufts. S1pr2 immunolabeling was used to assess receptor localization relative to the tubular epithelium and cilia. Myeloid cells and mitotic cells were identified using anti-Lcp1 and anti-phosphorylated histone H3 (pH3) antibodies, respectively. YAP and TAZ were examined in proximal and distal transverse tubular sections, with Na⁺/K⁺-ATPase labeling to identify epithelial boundaries and TO-PRO-3 staining to delineate nuclei.

For section immunofluorescence, embryos were fixed in 2% paraformaldehyde supplemented with 0.1% Tween 20, embedded in 4% NuSieve GTG low-melting agarose (Lonza), and cut into 50 μm transverse sections using a Leica VT1000M vibratome, permeabilized, and incubated with primary antibodies followed by fluorophore-conjugated secondary antibodies.

### Microscopy and Image Acquisition

Whole-mount and sectioned specimens were examined using transmitted-light and fluorescence microscopy, including confocal microscopy, following previously described imaging approaches.^21,25–27^ Transmitted-light images of 3β-Hsd staining were combined with fluorescence images of the vascular reporter *Tg(fli1:EGFP)^y^*^1^. Dorsal, dorsolateral, and lateral images were acquired to assess glomerular, tubular, vascular, and cardiac morphology, whereas transverse sections were used to evaluate epithelial morphology and subcellular protein distribution.

### Morphometric Analysis of Pronephric Glomeruli and Tubules

Glomerular boundaries were delineated on dorsal confocal images of *Tg(wt1b:GFP)^li^*^1^ embryos at the stages indicated. For each embryo, the mean perimeter of the left and right glomeruli was calculated and used as the morphometric endpoint in the cross-species rescue and single- or double-knockdown and pharmacological experiments. In 5-dpf *s1pr2^m^*^93^ mutants and wild-type siblings, glomerular size was assessed by measuring the long-axis length, short-axis length, and perimeter of the glomerular profiles.

Tubular tortuosity was quantified in 5-dpf larvae using Na⁺/K⁺-ATPase immunofluorescence to trace the pronephric tubules and ducts. The lengths of the left and right tubular paths (AC and BC) and the straight-line distance (MC) between the midpoint (M) of their anterior endpoints and their common posterior endpoint (C) were measured. The tortuosity index was calculated as follows for each larva:

Tortuosity index = [(AC path + BC path)/2 – MC]/MC

### Quantification of Myeloid Cell Infiltration and Tubular Cell Proliferation

Myeloid cell association with the pronephros was assessed in *s1pr2^m^*^93^ mutants and wild-type siblings at 2.5 dpf by Lcp1 immunofluorescence. Lcp1-positive cells associated with the left pronephric tubule and duct were counted using Na⁺/K⁺-ATPase labeling to identify the renal epithelium. Tubular epithelial mitosis was assessed at 3.5 dpf by counting pH3-positive cells within the left pronephric tubule and duct. The number of labeled cells per embryo was used for statistical comparisons.

### Quantification of Protein Expression and Subcellular Localization by Immunofluorescence

For comparison of renal S1pr2 abundance in the zebrafish ADPKD model, mean S1pr2 fluorescence intensity was measured in proximal pronephric tubules identified by wt1b-driven GFP in standard control and *pkd2* MO–injected embryos. Six sections from three embryos were analyzed per group.

YAP and TAZ localization was assessed in proximal and distal pronephric transverse sections from 3.5-dpf *s1pr2^m^*^93^ mutants and wild-type siblings. The Na⁺/K⁺-ATPase signal delineated the basolateral epithelium, and TO-PRO-3 identified nuclei. The luminal aspect of the tubular epithelium was designated the apical region. The nuclear-to-cytoplasmic and apical-to-cytoplasmic fluorescence intensity ratios were determined for YAP or TAZ in individual cells; 40 cells from five embryos per group were analyzed.

### Immunoblotting and Densitometric Analysis

For each sample, 30 zebrafish embryos at 3 dpf were deyolked, washed in ice-cold PBS containing protease and phosphatase inhibitors (cOmplete and PhosSTOP), and homogenized in 60 μl of 2× Laemmli sample buffer containing 5% 2-mercaptoethanol. Lysates were heated at 95°C for 5 minutes and centrifuged at 16,000 × g for 2 minutes at 4°C. Supernatants (25 μl per lane) were separated on 4-15% Mini-PROTEAN TGX Precast Protein Gels (Bio-Rad, #4561084) and transferred onto 0.45-μm PVDF membranes. Membranes were blocked with 5% BSA in TBST for 1 hour at room temperature and incubated overnight at 4°C with anti-S1PR2 or anti-GAPDH primary antibodies, followed by incubation with the corresponding secondary antibodies. Immunoreactive bands were detected by enhanced chemiluminescence. Membranes were stripped and reblocked as needed for sequential probing. Protein signals were developed using an ECL reagent (PerkinElmer, MA, USA) and detected using a Multigel-21 digital system (Hung Chong, Taiwan). Relative intensity was analyzed using ImageJ software (National Institutes of Health, Bethesda, MD, USA). S1pr2 protein levels were quantified by densitometry and normalized to Gapdh.

### Analysis of Publicly Available Transcriptomic Datasets from Mouse and Human ADPKD Kidneys

Previously generated gene expression datasets were obtained from the NCBI Gene Expression Omnibus (GEO). No new mouse or human kidney transcriptomic data were generated for this analysis. For the mouse ADPKD model, RNA sequencing data from inducible kidney-specific *Pkd1*-deficient mice (GSE231304) were analyzed.^28^ Microdissected renal microdomains were classified in the original study as F4/80-low noncystic, F4/80-low cystic, or F4/80-high cystic. Transcript abundance, expressed as transcripts per million (TPM), was compared among groups for genes associated with S1P metabolism and signaling (*S1pr2, Spns2, Sphk1,* and *Sphk2*), cell proliferation (*Pcna* and *Myc*), and YAP-associated transcriptional responses (*Ctgf, Cyr61, Amotl2, Anln, Axl,* and *Col12a1*). The analyzed samples comprised three kidneys with two replicate measurements per kidney.

For human ADPKD, two independent expression datasets were examined. GSE289843 contains RNA sequencing profiles from healthy kidneys (four tissue samples from four individuals), microcystic tissue (four samples from two patients), and cystic tissue (40 samples from four patients with PKD1-associated ADPKD). Log₂-normalized transcript counts were compared across these three groups. GSE7869 contains Affymetrix Human Genome U133 Plus 2.0 microarray profiles from five PKD1 polycystic kidneys, including small (<1 ml; n=5), medium (10-25 ml; n=5), and large (>50 ml; n=3) cysts, as well as minimally cystic tissue (n=5). Noncancerous renal cortical tissue from three nephrectomized kidneys with isolated renal cell carcinoma served as controls (n=3). Log₂-normalized microarray signal intensities were compared across the five groups. In both human datasets, the genes examined were *S1PR2, SPNS2, SPHK1, SPHK2, RHOA, ROCK1,* and *ROCK2*.^29,30^

### Statistical Analysis

Statistical analyses were performed using R (version 4.2.3), and graphs were generated using GraphPad Prism 8. All quantitative data are presented as mean ± standard error of the mean (SEM). Normality was assessed using the Shapiro–Wilk test. For two-group comparisons, equality of variances was assessed using the F-test. Normally distributed data were analyzed using an unpaired Student’s *t* test or Welch’s *t* test, depending on whether variances were equal or unequal, respectively. Non-normally distributed data were analyzed using the Mann–Whitney U test. For multiple-group comparisons, homogeneity of variances was assessed using the Brown–Forsythe test. Normally distributed data with homogeneous variances were analyzed using one-way analysis of variance (ANOVA) followed by Tukey’s multiple-comparison test. Non-normally distributed data with homogeneous variances were analyzed using the Kruskal–Wallis test followed by Dunn’s multiple-comparison test. Data with unequal variances were analyzed using Welch’s ANOVA followed by Dunnett’s T3 multiple-comparison test. A *P* value of less than 0.05 was considered statistically significant.

## RESULTS

### A deficiency of S1pr2 in zebrafish leads to inhibited kidney angiogenesis which is independent of the absence of blood flow

In the zebrafish *Tg(fli1:GFP)^y^*^1^ embryos with transgenic expression of vascular GFP florescence, we found that an inhibition of S1pr2 expression by the morpholino (MO) knockdown targeting translation initiation led to a disrupted kidney angiogenesis within the glomerular area, with apparent renal cystogenesis (n=36/36, Figure 1B-B’’). Meanwhile, the formation of steroidogenic interrenal tissue, the teleostean counterpart of mammalian adrenal cortex, was largely unaffected in the *s1pr2* morphant as compared to the STD-MO injected control. While all *s1pr2* morphants displayed typical cardiac bifida phenotype fully phenocopying the *s1pr2* mutant *miles apart*, the general development of embryonic blood vasculature, including intersegmental and subintestinal vessels, were not inhibited (n=36/36, Figure 1D-D’’). As the cardia bifida phenotype in *s1pr2* morphants results in an absence of blood flow, the question arises whether the kidney cyst formation was due to a loss of cardiac function. We therefore utilized the MO against *troponin T2* (*tnnt2*) to inhibit heartbeat and hence blood flow in the embryo, in order to check whether the cystogenesis and defective renal angiogenesis in the *s1pr2* morphant was correlated with the heart defect. The *tnnt2* morphant demonstrated defective central migration of bilateral kidney primordia as described in previous studies^22,31^; yet glomerular angiogenesis was not affected, and no kidney cystogenesis was detected (n=35/35, Figure 1C-C’’). The renal phenotype of *tnnt2* morphants were consistent with earlier studies^32,33^, supporting that the renal cystogenesis phenotype in the *s1pr2* morphant is not due to a disrupted blood flow. Moreover, our previous studies have shown that neither the absence of blood vasculature nor disrupted cardiac migration in the zebrafish embryo resulted in the formation of kidney cysts.^22,27^ We therefore hypothesize that S1PR2 may be involved in the molecular mechanism of kidney cystogenesis, which is not reported before and needs to be investigated.

**Figure 1.**
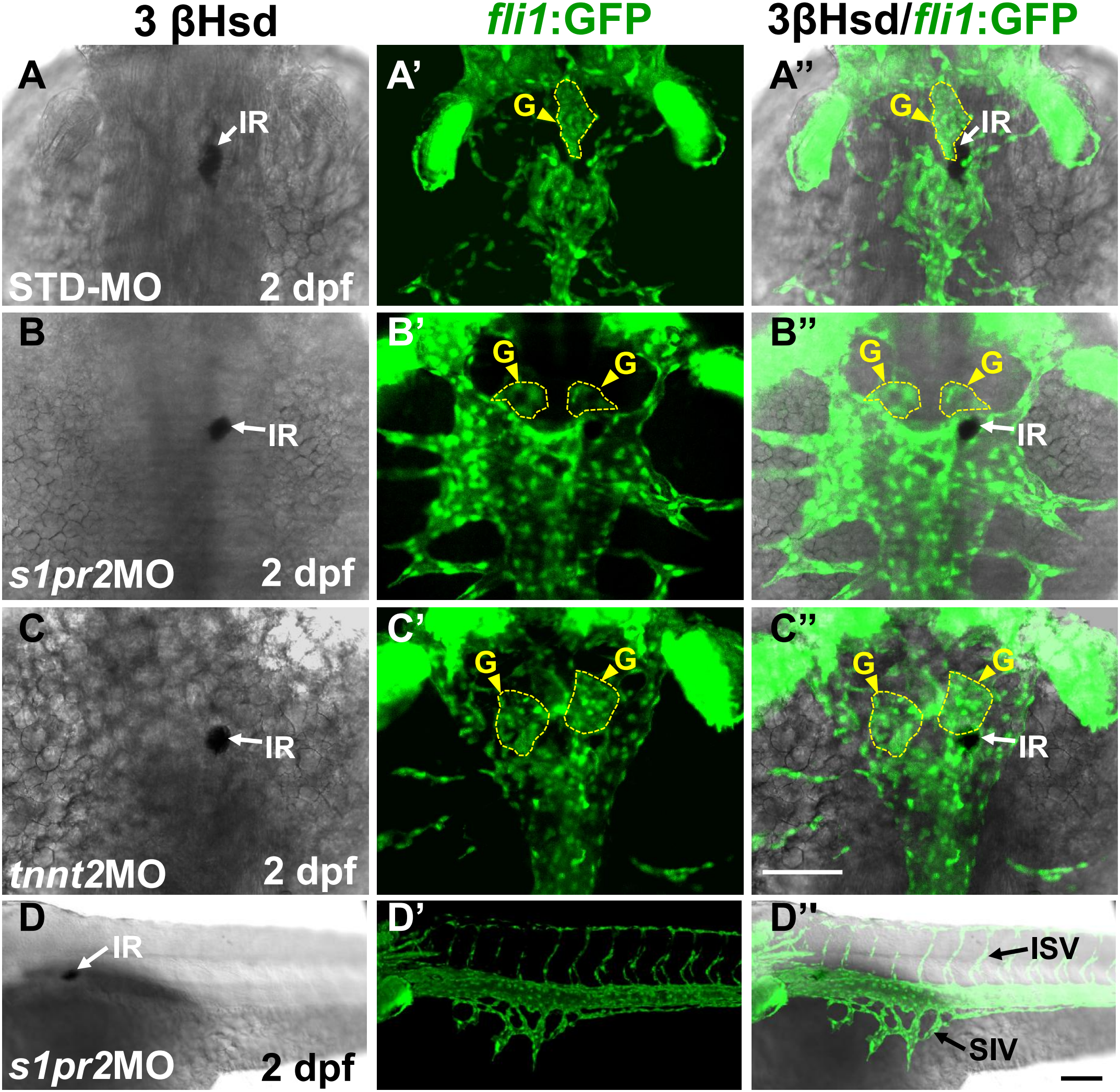
S1pr2 deficiency impairs pronephric angiogenesis in zebrafish. (A-C’’) Dorsal views of the midtrunk of 2-dpf *Tg(fli1:GFP)^y^*^1^ embryos injected with STD-MO (A–A’’), *s1pr2* MO (B-B’’), or *tnnt2* MO (C-C’’), respectively. Anterior is at the top. (D-D’’) Lateral views of a 2-dpf *s1pr2* morphant, showing the intersegmental and subintestinal vasculature. Anterior is to the left. Interrenal tissue is visualized by 3β-hydroxysteroid dehydrogenase (3βHsd) activity staining (A-D); and blood vessels are labeled by green fluorescent protein (GFP). Merged images are shown in (A’’-D’’). Yellow arrowheads indicate glomeruli, whose boundaries are delineated by dashed yellow lines. White arrows indicate steroidogenic interrenal tissue. Images are representative of 42 control embryos, 36 *s1pr2* morphants, and 30 *tnnt2* morphants from two independent experiments. Scale bar, 100 μm. dpf, days postfertilization; G, glomerulus; IR, interrenal tissue; ISV, intersegmental vessel; MO, morpholino; SIV, subintestinal vessel; STD-MO, standard control morpholino.

### A disruption of the Sphk/Spns2/S1pr2 axis in zebrafish promotes cystogenesis of the pronephric kidney

In order to validate that kidney cyst formation is induced by a deficiency of S1pr2 in the zebrafish, the *s1pr2*MO was injected into the *Tg(wt1b:GFP) ^li^*^1^ embryo where both glomerulus and proximal tubules of the kidney are marked by GFP ^34^ (Figure 2). Consistent with the results in the *Tg(fli1:GFP)^li^*^1^ fish, all of the *s1pr2* morphants at 2 days post fertilization (dpf), a stage when the embryonic kidney starts to function, demonstrated cystogenesis of the kidney glomeruli (n=21/21), as compared to the STD-MO-injected control embryos where podocytes successfully converged at the midline ((n=17/17). The kidney cyst phenotype in the *s1pr2* morphant appeared similar to what was demonstrated in the *pkd2* morphants (n=27/27), an established zebrafish model of ADPKD^35^. Moreover, the MO against the *sphingolipid transporter 2* (*spns2*) gene led to evident kidney cystogenesis (n=15/15), suggesting an essential role of eS1P in the regulation of renal development and cystogenesis. The effects of *s1pr2*MO and *spns2*MO injections into the *Tg(wt1b:GFP)^li^*^1^ embryos have been verified by the cardia bifida morphology which fully phenocopies the *s1pr2* mutant (*miles apart*)^36^ and *spns2* mutant^37^. The effects of *pkd2*MO injection into *Tg(wt1b:GFP)^li^*^1^ embryos have also been confirmed by the characteristic ’curly up’ phenotype demonstrated by the *pkd2* mutant^38^. To further confirm that the synthesis of S1P is involved in the regulation of kidney development and cystogenesis by Spns2 and S1pr2, MOs against *sphk1* and *sphk2* were injected into *Tg(wt1b:GFP)^li^*^1^ embryos, respectively. Our results showed that 63.2% of *sphk1* morphants (n=24/38) and 59.1% of *sphk2* morphants (n=26/44) manifested kidney cyst formation, while both *sphk1* and *sphk2* morphants demonstrated cardiovascular defects as described previously^39,40^. The results of MO knockdowns against *s1pr2*, *spns2*, *sphk1* and *sphk2* together support that a perturbed S1P-S1pr2 axis leads to formation of kidney cysts in the zebrafish.

**Figure 2.**
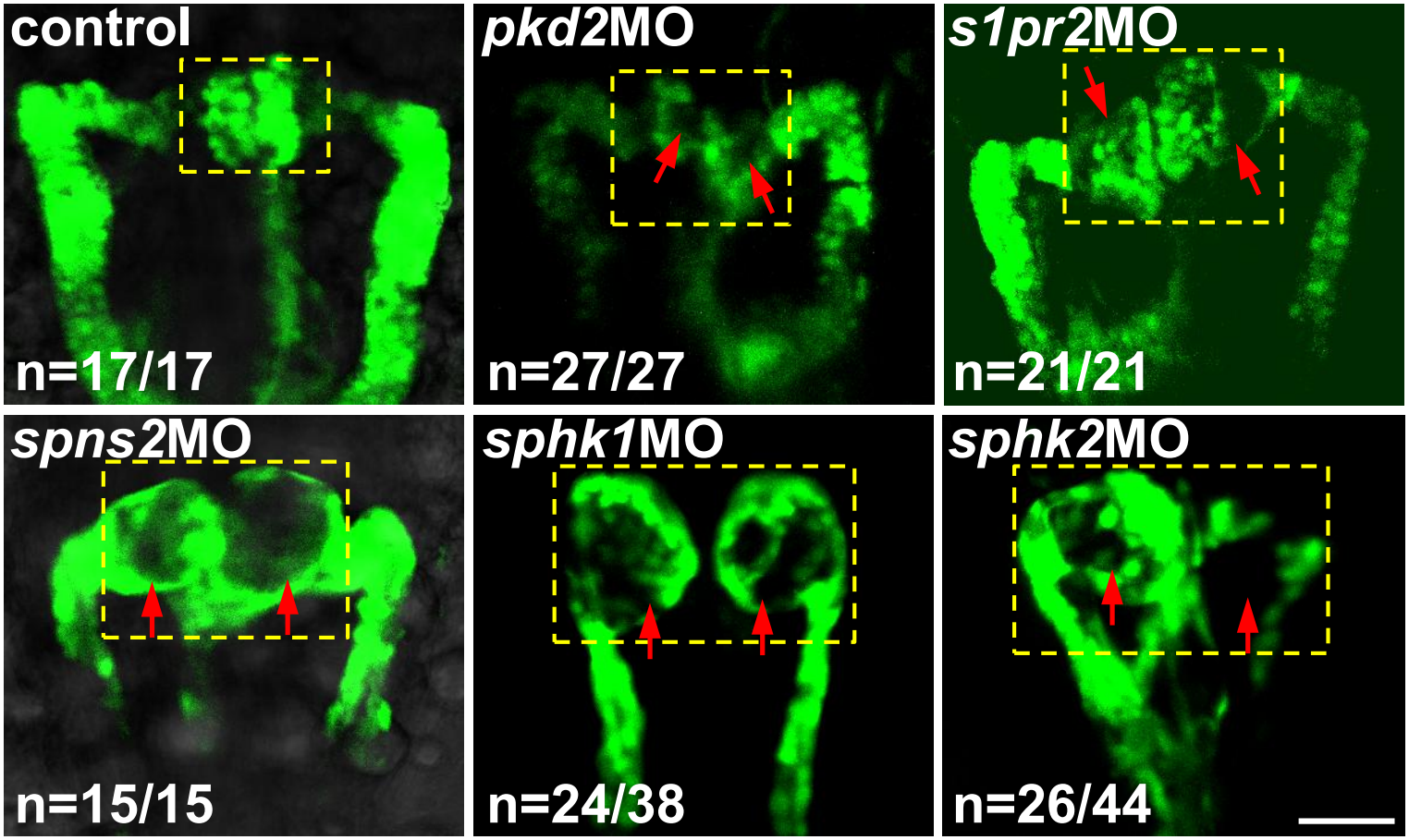
Disruption of the Sphk–Spns2–S1pr2 axis induces pronephric cysts in zebrafish. Representative confocal images of pronephric glomeruli and proximal tubules in 2-dpf *Tg(wt1b:GFP)^li^*^1^ zebrafish embryos injected with standard control MO or MOs targeting *pkd2*, *s1pr2*, *spns2*, *sphk1*, or *sphk2*, respectively; showing dorsal views with anterior at the top. Dashed yellow rectangles outline the glomerular region, and red arrows indicate cysts. Scale bar, 50 μm. MO, morpholino.

### Human and mouse S1PR2 rescue the glomerular defect in zebrafish *s1pr2* morphants

The results shown in Figure 3A and 3A’ indicate that the renal phenotype caused by *s1pr2* deficiency in zebrafish can be rescued by forced expression of either human or mouse S1PR2, supporting an evolutionarily conserved role of S1PR2 in renal development. Co-injection of pCS2^+^ expression plasmids containing human or mouse S1PR2 cDNA did not rescue cardiac bifida caused by the *s1pr2*MO injection (Figure 3B). While previous studies have shown that injections of wild-type zebrafish *s1pr2* mRNA restore the cardiac bifida phenotype in *s1pr2* mutants by 1 dpf ^11,41^, our results implicate a delayed S1PR2 expression from the injected pCS2^+^ plasmids, which may not provide sufficient S1PR2 activity during the early developmental window required for heart formation. In contrast, glomerular cyst dilation in *s1pr2* morphants at 2.5 dpf, a developmental window substantially later than the heart formation, was significantly alleviated by co-injection of either pCS2^+^hS1PR2 or pCS2^+^mS1PR2 (Figure 3A, A’). Sequence alignment has confirmed that the *s1pr2*MO does not target any sequence present in the pCS2^+^hS1PR2 or pCS2^+^mS1PR2 plasmids, supporting the specificity of the rescue effect. These findings indicate that the renal cystic phenotype caused by loss of S1PR2 activity can be rescued by mammalian S1PR2 orthologs, demonstrating a conserved *in vivo* function of S1PR2 across species.

**Figure 3.**
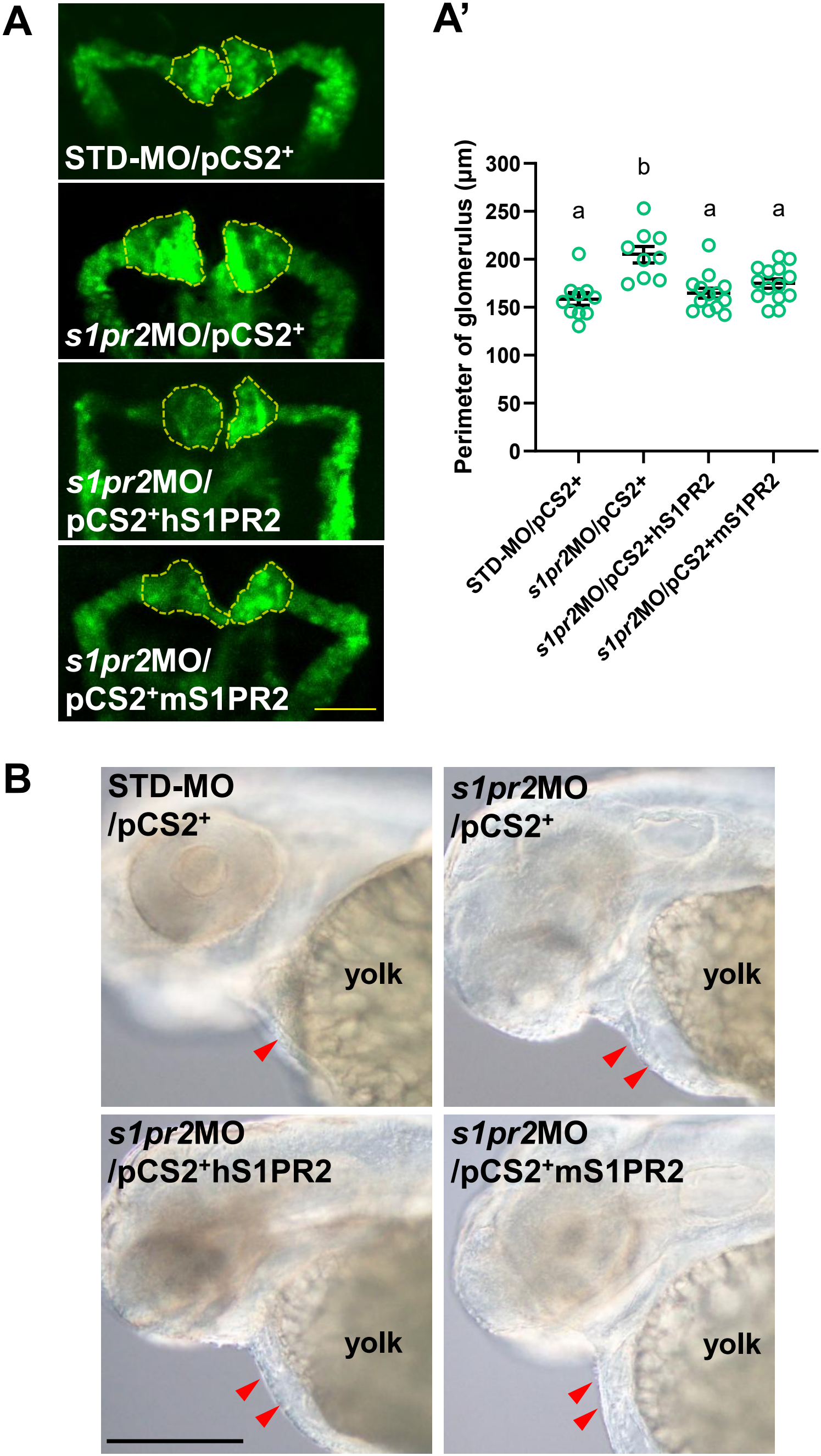
Human and mouse S1PR2 expression rescues glomerular enlargement but not cardiac abnormalities in S1pr2-deficient zebrafish. (A) Representative dorsal confocal images of bilateral glomeruli in *Tg(wt1b:GFP)^li^*^1^ embryos at 2.5 dpf, with anterior at the top. Embryos were coinjected with standard control MO and empty pCS2^+^ vector (n=10), *s1pr2* MO and empty vector (n=14), *s1pr2* MO and a human S1PR2 expression plasmid (pCS2^+^hS1PR2; n=9), or *s1pr2* MO and a mouse S1PR2 expression plasmid (pCS2^+^mS1PR2; n=13). Dashed yellow lines delineate glomerular boundaries. (A′) Glomerular perimeter, calculated for each embryo as the mean of the left and right glomerular perimeters. Each dot represents one embryo. Groups were compared by one-way ANOVA with Tukey multiple comparisons test; groups with no letter in common differ significantly (*P*<0.05). (B) Representative lateral views of cardiac morphology in the four injection groups, with anterior to the left. Red arrowheads indicate cardiac cavities. Scale bars, 20 μm (A, yellow) and 200 μm (B, black). MO, morpholino; STD-MO, standard control morpholino.

### The *s1pr2* mutation results in renal cyst formation and tubular tortuosity

The kidney phenotype of S1PR2 mutation has not been reported in any experimental animal model. To determine in the zebrafish model if the kidney cystogenesis phenotype of *s1pr2* morphants mirrors that of the *s1pr2* mutant, the pronephric kidney phenotype of the *s1pr2^m^*^93^ mutant (formerly *miles apart*) which carries a recessive loss-of-function point mutation (R150H)^11^ was examined. To highlight the head kidney region, the *s1pr2^m^*^93^ mutants and their wild type siblings were subject to 3β-Hsd histochemical staining to label the steroidogenic interrenal tissue, which is immediately caudal to the pronephric glomeruli. The size of pronephric glomeruli, quantified by long and short axes as well as the perimeter, was significantly increased in the *s1pr2^m^*^93^ mutant as compared to the wild-type sibling control, at 5 dpf when the developing zebrafish has entered larvalhood (Figure 4A, B, B’, E). It is therefore concluded that the renal cystogenesis phenotype revealed by the *s1pr2* morphant was recapitulated by the *s1pr2^m^*^93^ mutation. Furthermore, the glomerular expansion in the *s1pr2^m^*^93^ mutant at 5 dpf suggests a persistent, progressive pathology driven by cellular defects rather than a temporary delay in early tissue elongation.

**Figure 4.**
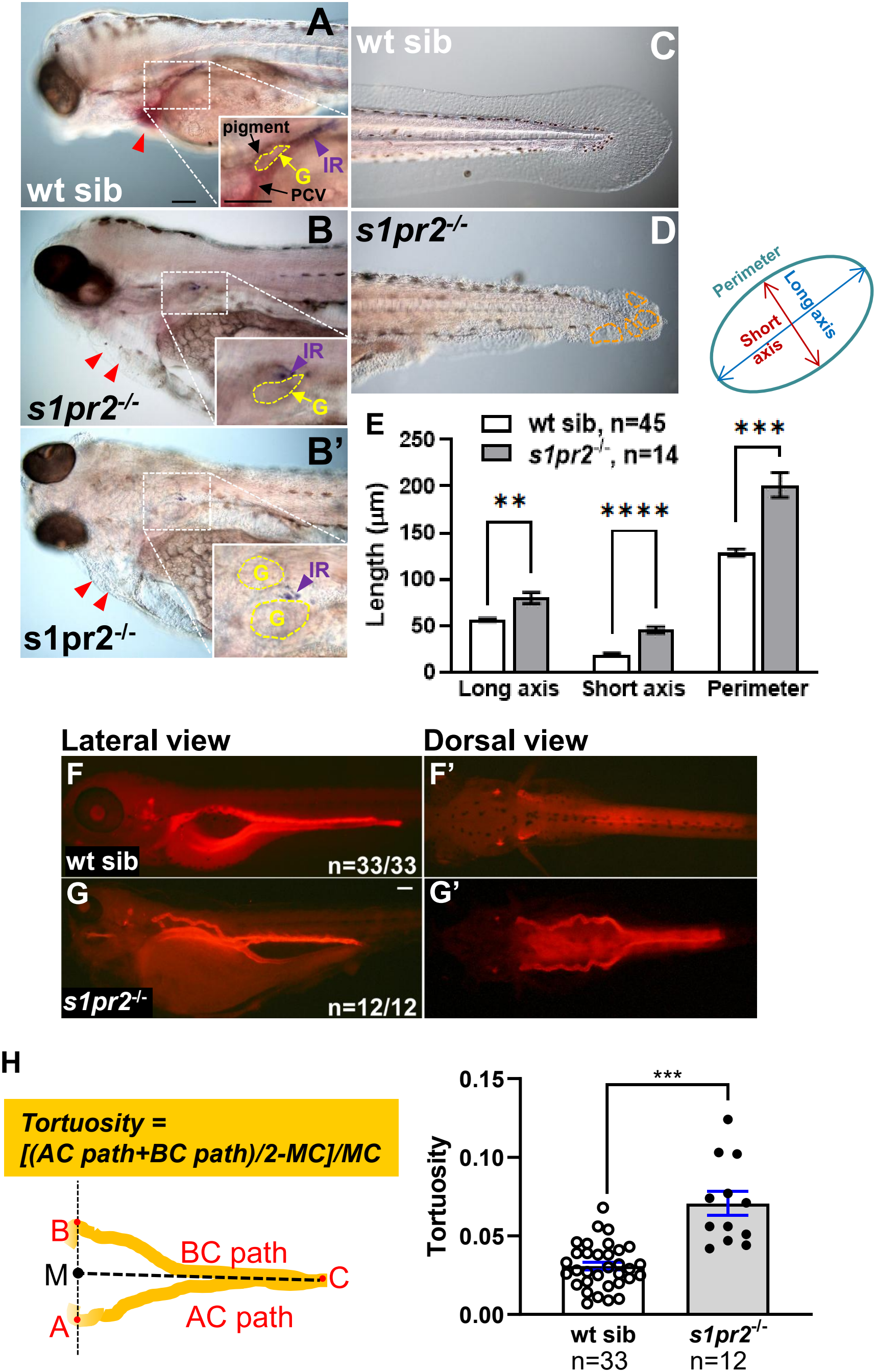
*s1pr2 ^m^*^93^ mutation in zebrafish causes glomerular enlargement and pronephric tubular tortuosity. (A–B′) Lateral (A and B) and dorsolateral (B′) views of the head kidney in wild-type siblings and homozygous *s1pr2^m^*^93^ mutants at 5 dpf. Insets show magnified regions indicated by dashed white boxes; dashed yellow lines delineate glomeruli, purple arrows indicate the interrenal tissue visualized by 3β-hydroxysteroid dehydrogenase activity staining, and red arrowheads indicate cardiac cavities. (C and D) Caudal finfolds of a wild-type sibling (C) and a mutant (D); dashed orange outlines indicate blisters. (E) Long-axis length, short-axis length, and perimeter of glomeruli (wild-type siblings, n=45; mutants, n=14); the schematic illustrates the measurements. (F–G′) Lateral (F and G) and dorsal (F′ and G′) views of pronephric tubules and ducts labeled by Na⁺/K⁺-ATPase immunostaining (red) in wild-type siblings (F and F′; n=33) and mutants (G and G′; n=12). (H) Schematic and quantification of tubular tortuosity, calculated as [(AC path + BC path)/2 − MC]/MC, where AC and BC are the lengths of the left and right renal tubular paths and MC is the straight-line distance from their anterior midpoint (M) to the common posterior endpoint (C). Each dot represents one larva. \*\**P*<0.005; \*\*\**P*<0.001; \*\*\*\**P*<0.0001. Scale bars, 50 μm (black) and 100 μm (white). G, glomerulus; IR, interrenal tissue; PCV, posterior cardinal vein; wt sib, wild-type sibling.

Apart from the kidney phenotype, the *s1pr2* mutants showed cardia bifida and median finfold blistering (Figure 4B, B’, D) which were consistent with previous findings and also recapitulated by the *s1pr2* morphant^42,43^.

By analyzing the renal tubular morphology through staining the Na^+^/K^+^-ATPase, we noted that *s1pr2^m^*^93^ mutants displayed abnormally tortuous pronephric tubules at 5 dpf as compared to their wild-type siblings, with the position of tubule convolution shifted distally (Figure 4F-H). This implicates that the architecture and function of the kidney tubules were defective upon a deficiency of S1pr2 protein.

### Altered distribution pattern of S1pr2 protein is correlated with compromised cilia formation at renal tubular epithelium of the *s1pr2^m^*^93^ mutant

We have analyzed the localization of S1pr2 in the zebrafish kidney, as well as its distribution pattern relative to the cilia at tubular cells. In the wild type sibling of *s1pr2^m^*^93^ mutant in the *Tg(wt1b:GFP)^li^*^1^ background, S1pr2 is detected at the kidney epithelium of proximal convoluted tubules, with localized punctate pattern of expression (Figure 5A, A’). As the *Tg(wt1b:GFP)^li^*^1^ line delineates proliferating pronephric cells, the wild-type S1pr2 protein was distributed at the periphery of GFP-positive tubular cells (red and white signals in Figure 5A and A’ respectively), while the mutant S1pr2 was absent at the periphery of but sequestered inside the GFP-positive tubular cells (Figure 5B, B’). Our observation is consistent with previous results in HEK293T cell assays that the missense R150H mutation of S1PR2, encoded by the zebrafish *s1pr2^m^*^93^ mutant allele, results in an intracellular localization at vesicles, while the wild-type S1pr2 protein is located at the cell surface.^44^ Moreover, our results in the zebrafish kidney tubule is consistent with the localization of S1PR2 protein at the human kidney tubular epithelium (Figure S1)

**Figure 5.**
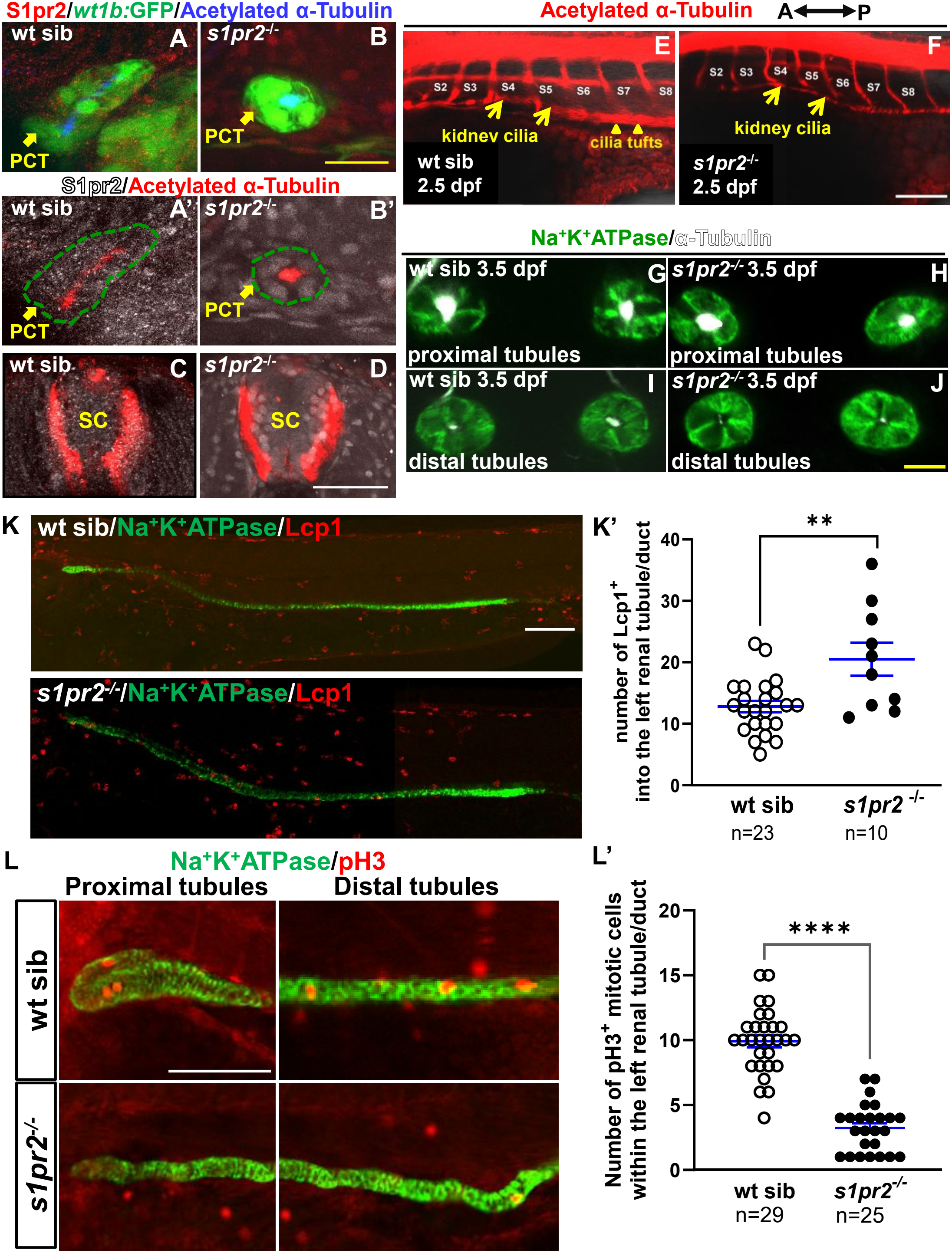
*s1pr^m^*^93^ mutation in zebrafish alters pronephric ciliary morphology and is associated with increased myeloid cell infiltration and reduced tubular cell proliferation. (A–D) Immunofluorescence images of vibratome sections of wild-type siblings (A, A′, and C) and homozygous *s1pr2^m^*^93^ mutants (B, B′, and D) at 2.5 dpf. Proximal convoluted tubules (PCT) are identified by the *wt1b:GFP* reporter (green; A and B); acetylated α-tubulin labels cilia (blue in A and B; red in A′–D). S1pr2 is shown in red (A and B) or pseudocolored white (A′–D). Dashed green lines outline the tubules; yellow arrows identify the PCT. (C and D) S1pr2 immunostaining in the spinal cord (SC). (E and F) Lateral views of acetylated α-tubulin–positive kidney cilia (red) at 2.5 dpf in wild-type siblings and mutants, respectively. Yellow arrows indicate kidney cilia, yellow arrowheads indicate ciliary tufts, and S2–S8 denote somites 2–8. A, anterior; P, posterior. (G–J) Cross sections of proximal (G and H) and distal (I and J) pronephric tubules at 3.5 dpf in wild-type siblings (G and I) and mutants (H and J), labeled for Na⁺/K⁺-ATPase (green) and α-tubulin (white). (K and K′) Representative images and quantification of Lcp1-positive myeloid cells associated with the left pronephric tubule/duct at 2.5 dpf (wild-type siblings, n=23; mutants, n=10). (L and L′) Representative images and quantification of phosphorylated histone H3 (pH3)–positive mitotic cells within the left pronephric tubule/duct at 3.5 dpf (wild-type siblings, n=29; mutants, n=25). Na⁺/K⁺-ATPase is green; Lcp1 (K) and pH3 (L) are red. Each dot represents one embryo. Unpaired *t* tests, \*\**P*<0.005; \*\*\*\**P*<0.0001. Scale bars, 20 μm (yellow) and 50 μm (white). Lcp1, lymphocyte cytosolic protein 1; wt sib, wild-type sibling.

Both tubular and cilia morphologies were altered in the proximal convoluted tubules of the *s1pr2^m^*^93^ mutant (Figure 5A, A’, B, B’). In the wild type sibling, the S1pr2 protein located at the apical side of the proximal convoluted tubular epithelium was found to align or closely associate with the cilia (Figure 5A’). In contrast, the mutant S1pr2 at the kidney tubular epithelium was dissociated with the cilia (Figure 5B’). Additionally, enriched S1pr2 expression was found closely associated with acetylated microtubules at the white matter of spinal cord in the wild type, while the association was defective in the *s1pr2^m^*^93^ mutant (Figure 5C, D). While defective cilia structure and function are central to the etiology of kidney cysts, we observed impaired development of cilia tufts along kidney tubules in the *s1pr2^m^*^93^ mutant as compared to its wildtype sibling control (Figure 5E, F). Vibratome cross-sectional analysis revealed more pronounced morphological changes in cilia tufts within the distal tubules (Figure 5I, J) compared to the proximal straight tubules (Figure 5G, H). Our results suggest that aberrant subcellular distributions of mutant S1pr2 may lead to disrupted S1P-S1pr2 signaling in kidney tubules.

### *s1pr2* mutation led to enhanced tissue inflammation and decreased cell proliferation of the pronephric tubular epithelium

Interstitial infiltration of macrophages and other inflammatory cells have been reported in human as well as animal models of PKD.^45^ In ADPKD, interstitial inflammation is known to contribute to cell proliferation and cyst formation.^46^ To examine whether the kidney cyst formation in the *s1pr2^m^*^93^ mutant was correlated with interstitial inflammation, the expression of Lymphocyte Cytosolic Protein 1 (LCP1) that is a pan-leukocyte marker and labels the myeloid lineage in the zebrafish embryo^47^ was analyzed by immunohistochemistry (IHC) (Figure 5K, K’). The assay was carried out at 2.5 dpf, which is at the transition window where the innate immune cells derived from the yolk sac and intermediate cell mass first interface with a structurally mature kidney and are responsive to renal tubular injury^48^. Our results showed that the myeloid infiltration into the pronephros was significantly increased in the *s1pr2^m^*^93^ mutant as compared to wild-type siblings.

However, the increased myeloid infiltration into the kidney tubule of the *s1pr2^m^*^93^ mutant did not contribute to increased cell proliferation. IHC analysis showed that the pH3^+^ proliferating cells were decreased in the kidney tubular epithelium of the *s1pr2^m^*^93^ mutant, as compared to the wild type sibling control (Figure 5L, L’). The results in Figure 5K, K’, L and L’ therefore indicate that S1pr2 deficiency promotes myeloid infiltration into the pronephros but does not induce the proliferative response typically associated with inflammation-driven cystogenesis. Instead, renal cyst formation in the *s1pr2^m^*^93^ mutant is accompanied by reduced tubular epithelial proliferation, suggesting a distinct pathogenic mechanism.

### Abnormal upregulation of *s1pr2/S1pr2* gene expressions in the ADPKD models of zebrafish and mice

While S1PR2 appears to be a hallmark in acute kidney injury as well as chronic kidney diseases, how it is implicated in ADPKD is unknown. In the zebrafish *pkd2* morphant which models ADPKD, the S1pr2 protein is upregulated up to 2 fold in the whole embryo as analyzed by western analysis (Figure 6A); and IHC analysis revealed an evident enrichment of S1pr2 at the kidney tubule (Figure 6B). It is therefore of interest to explore the role of S1PR2 in the disease progression of ADPKD.

**Figure 6.**
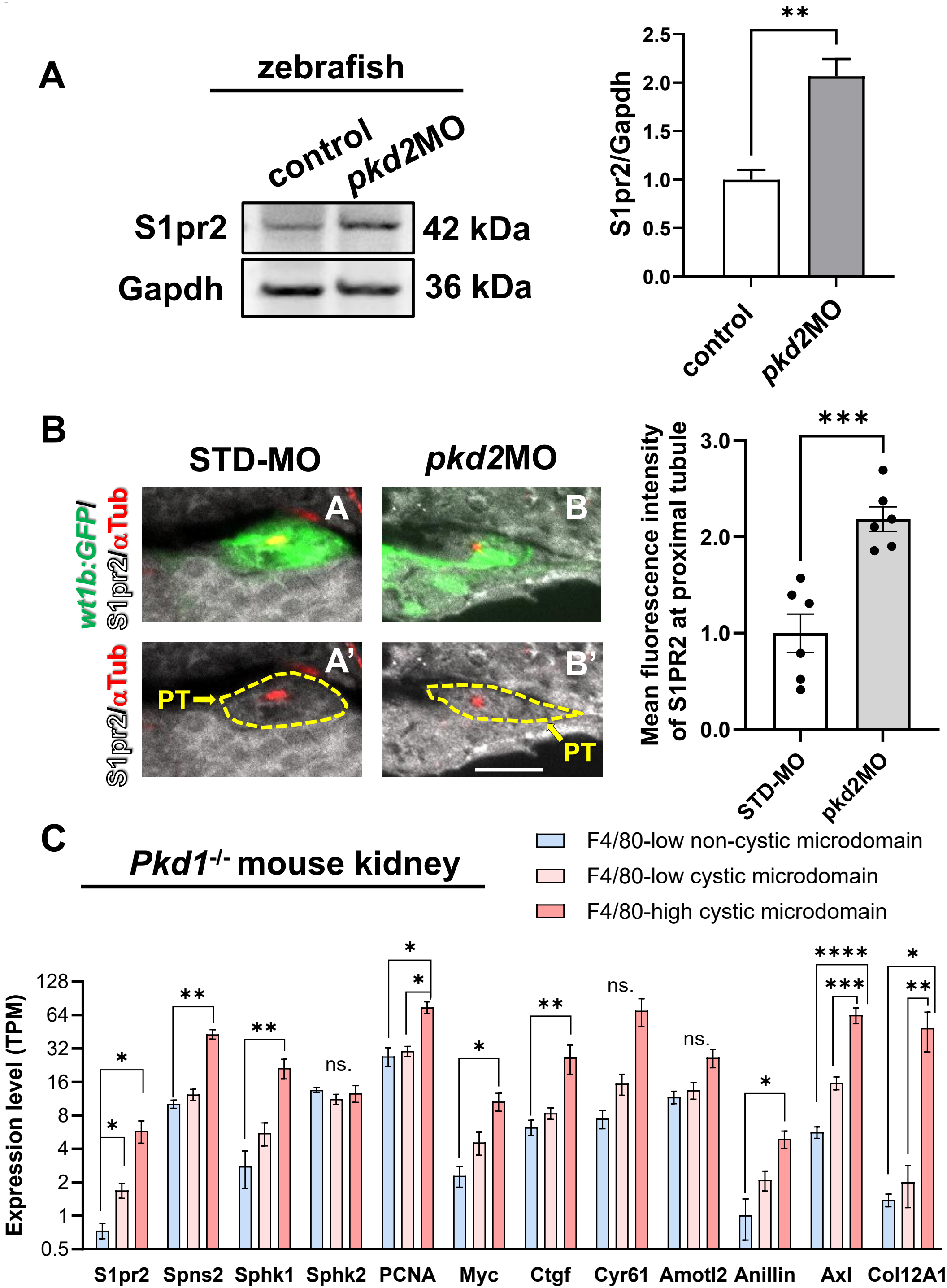
S1pr2 expression is increased in zebrafish and mouse models of ADPKD. (A) Representative immunoblot and densitometric quantification of S1pr2 protein in control zebrafish embryos and *pkd2* morphants, normalized to Gapdh. Unpaired *t* test, \*\**P*<0.01. (B) Representative cross sections and quantification of S1pr2 immunofluorescence in proximal pronephric tubules of standard control MO–injected embryos and *pkd2* morphants. Tubules are labeled by ectopic *wt1b:GFP* expression (green; upper images); S1pr2 is shown in white and α-tubulin (αTub) in red. Dashed yellow lines and arrows identify the proximal tubules (PT). Mean S1pr2 fluorescence intensity was quantified in six sections from three embryos per group; each dot represents one section. Unpaired *t* test, *P*=0.0005 (***). Scale bar, 20 μm. (C) Reanalysis of publicly available RNA sequencing data (Gene Expression Omnibus accession GSE231304) from *Pkd1*-deficient mouse kidneys. Transcript abundance (transcripts per million [TPM]) was compared across F4/80-low noncystic, F4/80-low cystic, and F4/80-high cystic microdomains. Data were obtained from three kidney samples, with two replicates per sample. Welch ANOVA was used for *S1pr2*, *Sphk2*, *Myc*, *Cyr61*, and *Amotl2*; Kruskal–Wallis tests for *Sphk1*, *Spns2*, *Pcna*, *Ctgf*, *Anln*, and *Col12a1*; and one-way ANOVA for *Axl*. \**P*<0.05; \*\**P*<0.01; \*\*\**P*<0.001; \*\*\*\**P*<0.0001; ns, not significant. Gapdh, glyceraldehyde-3-phosphate dehydrogenase; MO, morpholino; STD-MO, standard control morpholino.

The RNA expression of *S1pr2* in the mouse ADPKD model was examined by using a publicly available RNA-seq dataset GSE231304 consisting of microdissected samples representing kidney cyst-lining microdomains showing various severities of cyst progression, in the induced kidney specific *Pkd1* knockout mice^28^. A comparison was made among non-cystic, low-cystic and high-cystic microdomains dissected according to the relative levels of F4/80, a marker for murine macrophages. Analysis of the dataset revealed significant upregulation of *S1pr2*, *Spns2* and *Sphk1* at the cyst-lining microenvironment, during the progression of cyst formation (Figure 6C). Interestingly, the activated gene expressions of Sphk1-Spns2-S1pr2 axis at the cyst-lining microenvironment was accompanied by increased expression of cell proliferation markers PCNA and Myc. Consistent with the previous study that YAP-cMyc signaling promotes the development of ADPKD, an increase of YAP responsive genes including Ctgf, Anillin, Axl and Col12A1 were correlated with the severities of cyst formation. The results in zebrafish and mice suggest that S1pr2 upregulation may be linked to activated cell proliferation and YAP pathway during the disease progression of ADPKD.

### Differential regulation of S1P metabolism and S1PR2-associated signaling in human ADPKD cystic kidneys

Analysis of the RNA-seq dataset GSE289843 revealed that the mean expression levels of *S1PR2* and *SPHK1* in cystic kidney tissues from *PKD1-*associated ADPKD patients were 2.9- and 9.2-fold higher, respectively, than those in healthy kidney tissues, whereas neither gene was significantly upregulated in microcystic tissues (Figure S2A). The expression levels of ROCK1 and ROCK2, which encode downstream effectors of S1PR2-mediated RhoA signaling, exhibited similar trends of upregulation in cystic tissues, suggesting a potential enhancement of S1PR2-associated RhoA–ROCK signaling in established renal cysts. In contrast, the expression levels of *SPNS2* and *SPHK2* declined with increasing cystic severity. The differential regulation of these genes suggests that human ADPKD-associated cystogenesis involves selective remodeling of S1P metabolism and signaling rather than a coordinated upregulation of the entire S1P–S1PR2 pathway.

Consistent with the RNA-seq analysis, interrogation of the independent microarray dataset GSE7869 revealed upregulation of *SPHK1* and downregulation of *SPNS2* and *SPHK2* in cystic kidney tissues from ADPKD patients compared with normal renal tissues (Figure S2B). However, in contrast to the expression patterns observed in GSE289843, the expression levels of *S1PR2*, *ROCK1* and *ROCK2* were not significantly altered in cystic tissues. These findings suggest that transcriptional remodeling of S1P metabolism and transport is a reproducible feature of ADPKD-associated cystogenesis, whereas the transcriptional regulation of S1PR2 and its downstream effectors may be more context-dependent.

### Genetic and pharmacological inhibition of S1PR2 does not alleviate the *pkd2*-associated glomerular abnormality

Because *Pkd2* deficiency increases S1PR2 expression in both mouse and zebrafish models (Figure 6), we hypothesized that elevated S1PR2 expression might contribute to the ADPKD-associated renal phenotype. To test whether reduction of S1pr2 expression could suppress renal cystogenesis in a zebrafish model of ADPKD, the *s1pr2*MO was co-injected with *pkd2*MO into *Tg(wt1b:GFP)* embryos (Figure 7A, A’). The *s1pr2/pkd2* double morphants exhibited renal abnormalities comparable to those observed in either *pkd2* or *s1pr2* single morphants. These results suggest that downregulation of S1PR2 does not alleviate pkd2-associated renal cystogenesis, despite the increased expression of S1PR2 observed in the Pkd2-deficient context.

**Figure 7.**
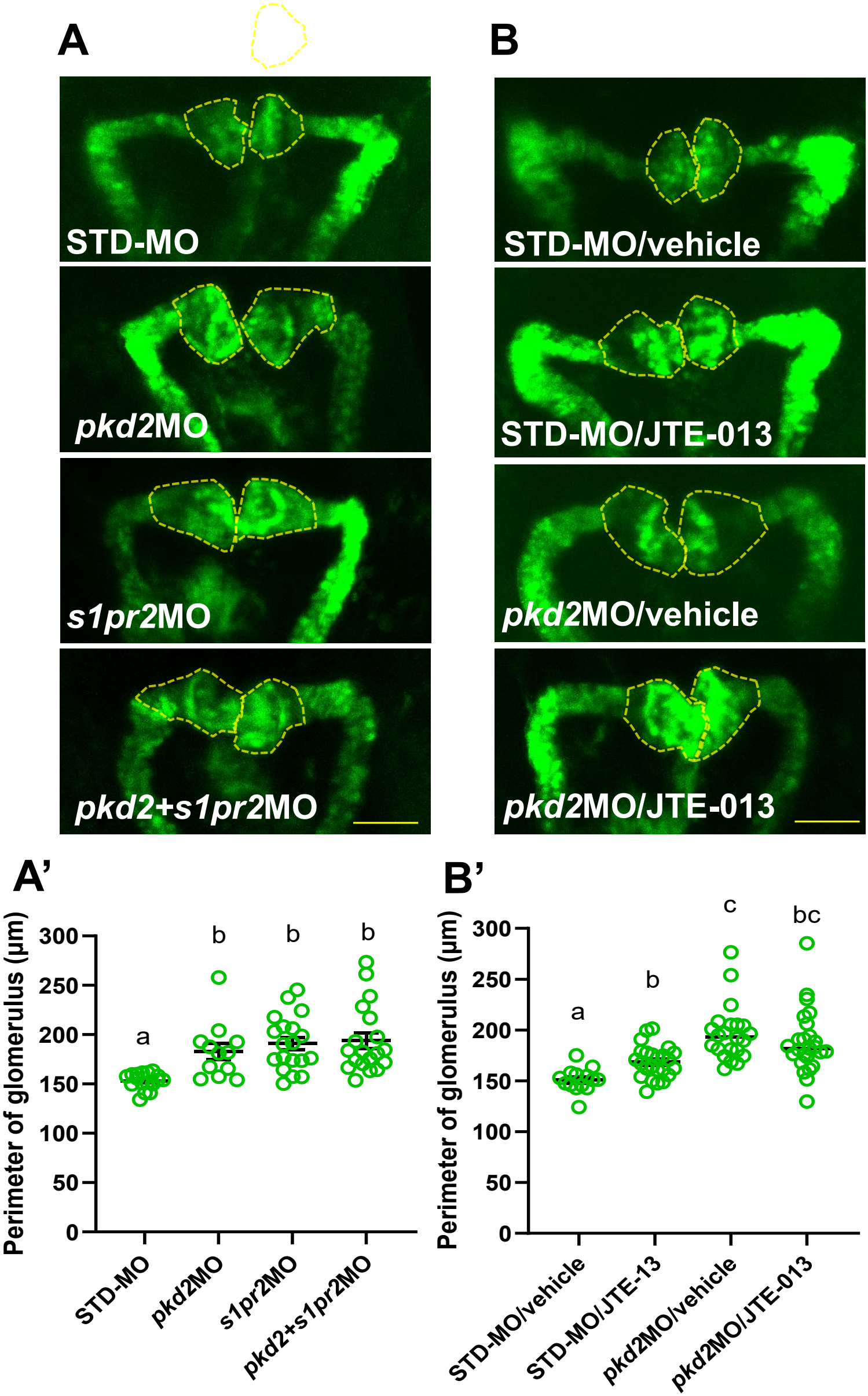
Genetic or pharmacologic inhibition of S1pr2 does not alleviate Pkd2 deficiency–associated glomerular enlargement. (A) Representative dorsal confocal images of glomeruli in *Tg(wt1b:GFP)* embryos injected with standard control MO (n=17), *pkd2* MO (n=12), *s1pr2* MO (n=19), or both *pkd2* and *s1pr2* MOs (n=19). (B) Representative images of embryos injected with standard control MO and treated with vehicle (n=14) or the S1PR2 antagonist JTE-013 (n=24), or injected with *pkd2* MO and treated with vehicle (n=22) or JTE-013 (n=25). Images were acquired at 2.5 dpf with anterior at the top; dashed yellow lines delineate glomeruli. (A′ and B′) Quantification of the mean perimeter of the bilateral glomeruli in the corresponding treatment groups. Each dot represents one embryo. Welch ANOVA with Dunnett T3 multiple comparisons tests was used; groups with no letter in common differ significantly (*P*<0.05). Scale bars, 20 μm. MO, morpholino; STD-MO, standard control morpholino.

To further examine the role of *s1pr2* in the ADPKD model and its relationship with *pkd2* during kidney development, *Tg(wt1b:GFP)* embryos were treated with the selective S1PR2 antagonist JTE-013, with or without the *pkd2*MO injection (Figure 7B, B’). JTE-013 was applied at 10 μM, a concentration previously shown to inhibit epithelial apoptotic cell extrusion in MDCK II cells and zebrafish larvae^23^. To avoid interference with the early requirement of S1pr2 in cardiomyocyte migration, embryos were treated with JTE-013 from 1 dpf onward. Imaging of GFP-positive glomerular podocytes in *Tg(wt1b:GFP)* embryos showed that JTE-013 treatment itself induced renal cystogenesis, consistent with the renal phenotypes observed after genetic knockdown or knockout of *s1pr2* in zebrafish. Moreover, JTE-013 treatment did not suppress the cystic glomerular phenotype of *pkd2* morphants. Together, the genetic knockdown and pharmacological inhibition results indicate that S1pr2 inhibition does not improve or rescue the *pkd2*-associated renal phenotype. These findings suggest that *s1pr2* deficiency and *pkd2* deficiency induce renal cystogenesis through mechanistically distinct pathways in zebrafish, despite the upregulation of S1PR2 expression in the zebrafish and mouse models of ADPKD (Figure 6).

### The *s1pr2^m^*^93^ mutation disrupts the subcellular distribution of YAP in the distal pronephric tubules

The combination of renal cystogenesis, aberrant ciliary morphology, increased myeloid cell infiltration, and reduced tubular cell proliferation in S1pr2-deficient zebrafish embryos is reminiscent of certain pathological features of NPHP and suggests that S1pr2 deficiency-associated cystogenesis may be mechanistically distinct from the hyperproliferative cystogenesis commonly associated with ADPKD. Given the differential regulation of YAP activity reported in ADPKD and NPHP^49^, together with previous findings that S1P–S1PR2 signaling promotes YAP nuclear localization and transcriptional activity in HEK293A cells^50^, we sought to determine whether renal cystogenesis in the *s1pr2^m^*^93^ mutant is associated with alterations in the subcellular distribution of YAP and TAZ.

IHC analyses were performed on transverse sections of the proximal and distal pronephric tubules of *s1pr2^m^*^93^ mutants and their wild-type siblings (Figure 8). In wild-type siblings, YAP exhibited prominent apical enrichment in the distal tubular epithelium, whereas such enrichment was less evident in the proximal tubules (Figure 8A). The preferential apical enrichment of YAP in the distal tubules was markedly diminished in the *s1pr2^m^*^93^ mutants. Quantitative analysis revealed a pronounced reduction in the apical/cytoplasmic YAP ratio, accompanied by a modest but statistically significant decrease in the nuclear/cytoplasmic YAP ratio, in the distal tubules of the mutants (Figure 8C). Neither ratio was significantly altered in the proximal tubules.

**Figure 8.**
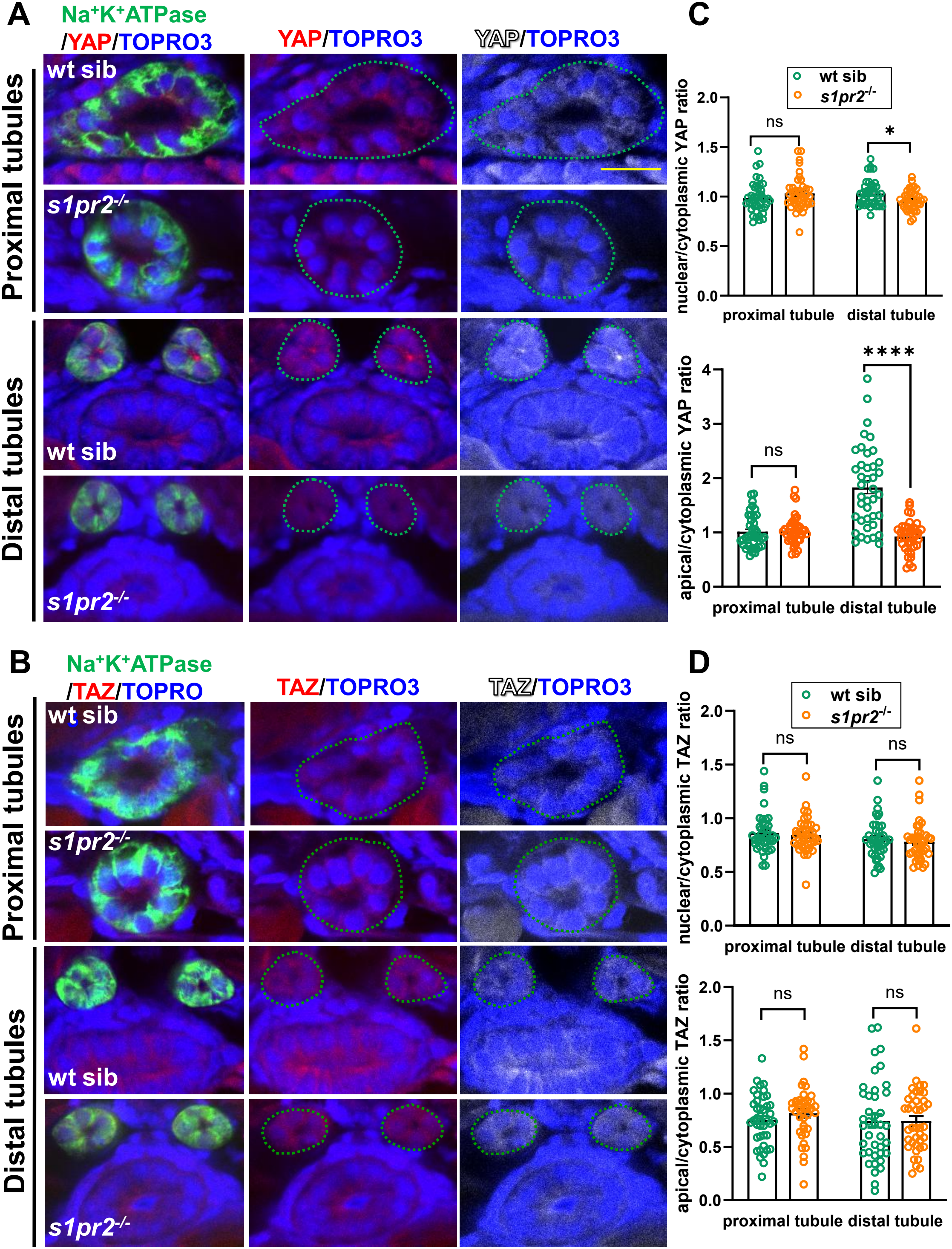
S1pr2 deficiency selectively reduces apical and nuclear YAP enrichment in distal pronephric tubules. (A and B) Representative confocal images of vibratome cross sections of proximal and distal pronephric tubules in wild-type siblings and homozygous *s1pr2^m^*^93^ mutants at 3.5 dpf. Immunofluorescence for YAP (A) or TAZ (B) is shown in red in the left and middle columns and pseudocolored white in the right column. Na⁺/K⁺-ATPase (green) labels tubular epithelium, and TO-PRO-3 (blue) labels nuclei. Dashed green lines delineate tubules. Images are representative of five embryos per group. Scale bar, 20 μm. (C and D) Quantification of nuclear-to-cytoplasmic (upper graphs) and apical-to-cytoplasmic (lower graphs) fluorescence intensity ratios for YAP (C) and TAZ (D). Each dot represents one cell; bars indicate mean±SEM (40 cells from five embryos per group). \**P*<0.05; \*\*\*\**P*<0.0001; ns, not significant. wt sib, wild-type sibling.

In contrast to YAP, TAZ did not exhibit prominent apical enrichment in the distal tubular epithelium of wild-type siblings (Figure 8B). Neither the nuclear/cytoplasmic nor the apical/cytoplasmic TAZ ratio differed significantly between the *s1pr2^m^*^93^ mutants and their wild-type siblings in either tubular region (Figure 8D).

Collectively, these results indicate that S1pr2 deficiency preferentially disrupts YAP compartmentalization in the distal pronephric tubular epithelium, with a particularly pronounced reduction in its apical enrichment, whereas the relative subcellular distribution of TAZ is not significantly altered. Given the roles of YAP in regulating cell proliferation, epithelial architecture, and ciliogenesis, its altered subcellular distribution is consistent with the renal phenotypes observed in S1pr2-deficient embryos (Figure 1–5 and 7). Moreover, the diminished apical enrichment and reduced relative nuclear accumulation of YAP, together with decreased tubular cell proliferation, further support the NPHP-like nature of S1pr2 deficiency-associated renal cystogenesis and suggest a role for S1pr2 in maintaining renal epithelial homeostasis through the regulation of YAP compartmentalization.

## DISCUSSION

The present study identifies S1pr2 as an important regulator of renal morphogenesis in the zebrafish. Given the well-established requirement for S1pr2 in cardiac morphogenesis^11,42^, a critical consideration in interpreting the renal abnormalities associated with S1pr2 deficiency is whether they arise secondarily from impaired circulation. Our comparative analysis indicates that the renal angiogenic defects associated with S1pr2 deficiency cannot be attributed solely to the absence of blood flow (Figure 1), suggesting an additional requirement for S1pr2 in renal development beyond its established role in cardiac morphogenesis. The induction of renal cystogenesis following disruption of Sphk, Spns2 or S1pr2 function further highlights the importance of coordinated S1P synthesis, extracellular transport and receptor-mediated signaling in establishing and maintaining renal architecture (Figure 2). The convergence of these loss-of-function phenotypes supports a functional requirement for the Sphk–S1P–Spns2–S1pr2 axis in renal morphogenesis. Furthermore, the rescue of the glomerular phenotype in S1pr2-deficient zebrafish by either human or mouse S1PR2 supports the specificity of the renal phenotype and suggests an evolutionarily conserved function of S1PR2 in renal development (Figure 3). Collectively, these findings extend the developmental significance of S1PR2 beyond its established roles in cardiovascular morphogenesis and identify S1P–S1PR2 signaling as an important component of renal epithelial homeostasis, the disruption of which may predispose the developing kidney to cystogenesis.

Having established the developmental requirement for S1pr2 in renal morphogenesis, we next considered the cellular basis of S1pr2 deficiency-induced cystogenesis and its relationship to the distinct pathogenic mechanisms underlying inherited cystic kidney diseases. Renal cystogenesis associated with S1pr2 deficiency was accompanied by pronounced tubular tortuosity and aberrant ciliary morphology (Figure 4), suggesting compromised structural organization of the renal tubular epithelium. Although S1pr2 did not exhibit apparent ciliary localization, the ciliary abnormalities observed upon S1pr2 deficiency raise the possibility that S1pr2 contributes to the maintenance of ciliary integrity indirectly through the regulation of epithelial organization (Figure 5). These findings suggest that disruption of S1P–S1pr2 signaling may lead to renal cystogenesis through perturbations of tubular architecture and ciliary homeostasis, rather than through a primary defect in a ciliary protein.

Another notable feature of S1pr2 deficiency-associated renal cystogenesis was the increased infiltration of myeloid cells into the renal microenvironment, accompanied by reduced rather than increased tubular cell proliferation (Figure 5). This contrasts with the well-established association between inflammation and epithelial hyperproliferation in ADPKD.^51^ Interestingly, tubular tortuosity, ciliary abnormalities and interstitial inflammation are also associated with NPHP, a cystic kidney disease characterized predominantly by tubulointerstitial pathology rather than extensive proliferative cyst expansion.^52^ The constellation of renal abnormalities observed upon S1pr2 deficiency thus shares certain pathological features with NPHP. Although S1PR2 is not an established NPHP-associated protein, our findings raise the possibility that dysregulation of non-ciliary signaling components may converge on cellular processes implicated in NPHP-associated cystogenesis.

While loss of S1pr2 function induces renal cystogenesis exhibiting certain pathological features reminiscent of NPHP, the upregulation of S1PR2 observed in ADPKD raises the possibility that S1PR2 may play distinct, context-dependent roles in different forms of cystic kidney disease. In contrast to the renal cystogenesis induced by S1pr2 deficiency, increased S1pr2 expression was observed in both zebrafish and mouse models of ADPKD (Figure 6), raising the question of whether elevated S1PR2 expression contributes to ADPKD-associated cystogenesis. Our analysis of publicly available human ADPKD transcriptomic datasets further revealed alterations in the expression of genes involved in S1P metabolism, transport and receptor-associated signaling (Supplemental figure 2). Notably, the upregulation of SPHK1 was consistent across both human datasets, whereas the alterations in S1PR2 and its downstream effector genes were less consistent. Such differences may reflect heterogeneity in disease progression, cellular composition of the cystic microenvironment and technical differences between transcriptomic platforms. Nevertheless, these observations suggest that dysregulation of S1P homeostasis is a feature of ADPKD, whereas the upregulation of S1PR2 may be dependent on the disease stage and cellular context.

Despite the increased S1pr2 expression in the zebrafish model of ADPKD, neither genetic nor pharmacological inhibition of S1pr2 alleviated the glomerular phenotype associated with *pkd2* deficiency (Figure 7). These findings argue against a simple model in which S1pr2 upregulation is a major pathogenic driver of pkd2-associated glomerular cystogenesis. Given the developmental requirement for S1pr2 in maintaining renal architecture, its upregulation in ADPKD may alternatively represent a compensatory response to compromised epithelial homeostasis or a secondary consequence of cyst-associated tissue remodeling. However, a potential contribution of S1PR2 to later stages of cyst progression cannot be excluded. Collectively, our findings highlight the complexity of S1P–S1PR2 regulation in cystic kidney disease and suggest that the functional significance of altered S1PR2 expression may depend on the underlying pathogenic context.

Precise regulation of YAP activity is critical for maintaining renal tubular architecture and homeostasis. Interestingly, ADPKD, ARPKD, and certain forms of NPHP are associated with opposing alterations in Hippo–YAP signaling. Increased YAP activity or nuclear accumulation has been demonstrated in the renal cystic epithelia of patients with ADPKD and ARPKD, as well as in experimental models of ADPKD, where YAP-dependent activation of c-Myc contributes to tubular cell hyperproliferation.^33,53,54^ In contrast, loss of NPHP4 or NPHP9 has been associated with cytoplasmic retention of YAP and reduced proliferative capacity.^55,56^ Previous loss-of-function studies in mice and zebrafish have also demonstrated an essential role for YAP in nephron morphogenesis and the prevention of renal cyst formation.^57,58^ Nevertheless, reducing total YAP levels in *Pkd1* mutant mice does not necessarily mitigate cystogenesis.^33,59^ These observations underscore the importance of appropriately regulated YAP activity in renal tubular homeostasis. In the present study, the pronounced loss of apical YAP enrichment in the distal pronephric tubules of the *s1pr2^m^*^93^ mutant was accompanied by a modest reduction in the nuclear/cytoplasmic YAP ratio, whereas the relative subcellular distribution of TAZ was not significantly altered (Figure 8). The diminished relative nuclear accumulation of YAP, together with reduced tubular cell proliferation (Figure 5), further supports the NPHP-like characteristics of S1pr2 deficiency-associated cystogenesis and suggests a pathological process distinct from the hyperproliferative cystogenesis commonly associated with ADPKD.

The preferential loss of apical YAP enrichment upon S1pr2 deficiency raises the possibility that the spatial organization of YAP, in addition to its transcriptional activity, contributes to renal tubular homeostasis. Notably, while YAP knockdown in zebrafish embryos causes pronephric cystogenesis, aberrant ciliary morphology, and disruption of basolateral epithelial polarity,^58^ basolateral polarity appears to be preserved in the *s1pr2^m^*^93^ mutant despite its cystic and ciliary phenotypes. This phenotypic distinction suggests that S1pr2 deficiency may affect specific aspects of YAP compartmentalization rather than cause a generalized loss of YAP function. Although the physiological significance of apically localized YAP in the kidney remains poorly understood, its association with epithelial junctional complexes through Merlin, Angiomotin, and RAB11A-dependent mechanisms in other cellular contexts supports a potential role in maintaining epithelial integrity.^60,61^ Given the involvement of S1PR2 in RhoA-mediated cytoskeletal remodeling, altered cytoskeletal or junctional organization may account for the disrupted YAP compartmentalization in the S1pr2-deficient pronephros.

Although the preferential loss of apical YAP enrichment in the S1pr2-deficient pronephros suggests a potential role for S1pr2 in regulating YAP compartmentalization, whether restoration of S1PR2 function can re-establish the normal subcellular distribution of YAP remains to be determined. Furthermore, whether altered YAP compartmentalization represents a primary consequence of impaired S1pr2 signaling or a secondary response to abnormal tubular morphogenesis is currently unclear. Future studies aimed at restoring specific subcellular pools of YAP will be important for establishing their functional contributions to S1pr2 deficiency-associated renal cystogenesis.

In conclusion, the present study identifies the Sphk–S1P–Spns2–S1pr2 axis as an important regulator of renal development and tubular homeostasis. Disruption of this axis in zebrafish results in renal cystogenesis accompanied by abnormal tubular morphogenesis, aberrant ciliary morphology, increased myeloid cell infiltration, and reduced tubular cell proliferation, collectively resembling certain pathological features of NPHP. The rescue of the glomerular defect by human and mouse S1PR2 supports functional conservation of its role in vertebrate renal development. Although S1PR2 and components of its associated signaling network are dysregulated in ADPKD, inhibition of S1pr2 does not alleviate the glomerular abnormalities associated with Pkd2 deficiency, suggesting a more complex relationship between S1PR2 signaling and renal cystogenesis. Importantly, the preferential loss of apical YAP enrichment in the S1pr2-deficient pronephros identifies altered YAP compartmentalization as a potential molecular feature underlying impaired renal tubular homeostasis. Together, these findings highlight the importance of appropriately regulated S1P–S1PR2 signaling in maintaining renal tubular integrity and provide a basis for further investigation into its context-dependent roles in cystic kidney diseases.

## Authors’ contributions

Hsien-Fu Chiu and Yi-Wen Liu conceived the study, designed the experiments and prepared the manuscript. Hsien-Fu Chiu, Yi-Wen Liu, Guan-Yi Tsai, Yu-Shan Huang, Chen-Wei Su, Wei-Leng Chen, Mei-Jen Chen and Chih-Wei Chou performed the experiments and analyzed the data. Rong-Ze Hu carried out bioinformatics analysis.

## Acknowledgements

We thank Prof. Christoph Englert for the kind gift of the *Tg(wt1b:GFP)^li^*^1^ zebrafish strain; the Taiwan Zebrafish Core Facility at NHRI (TZCF@NHRI) and the Taiwan Zebrafish Core Facility at Academia Sinica (TZCAS) for assistance with fish culture.

---

**Supplemental Figure 1.**
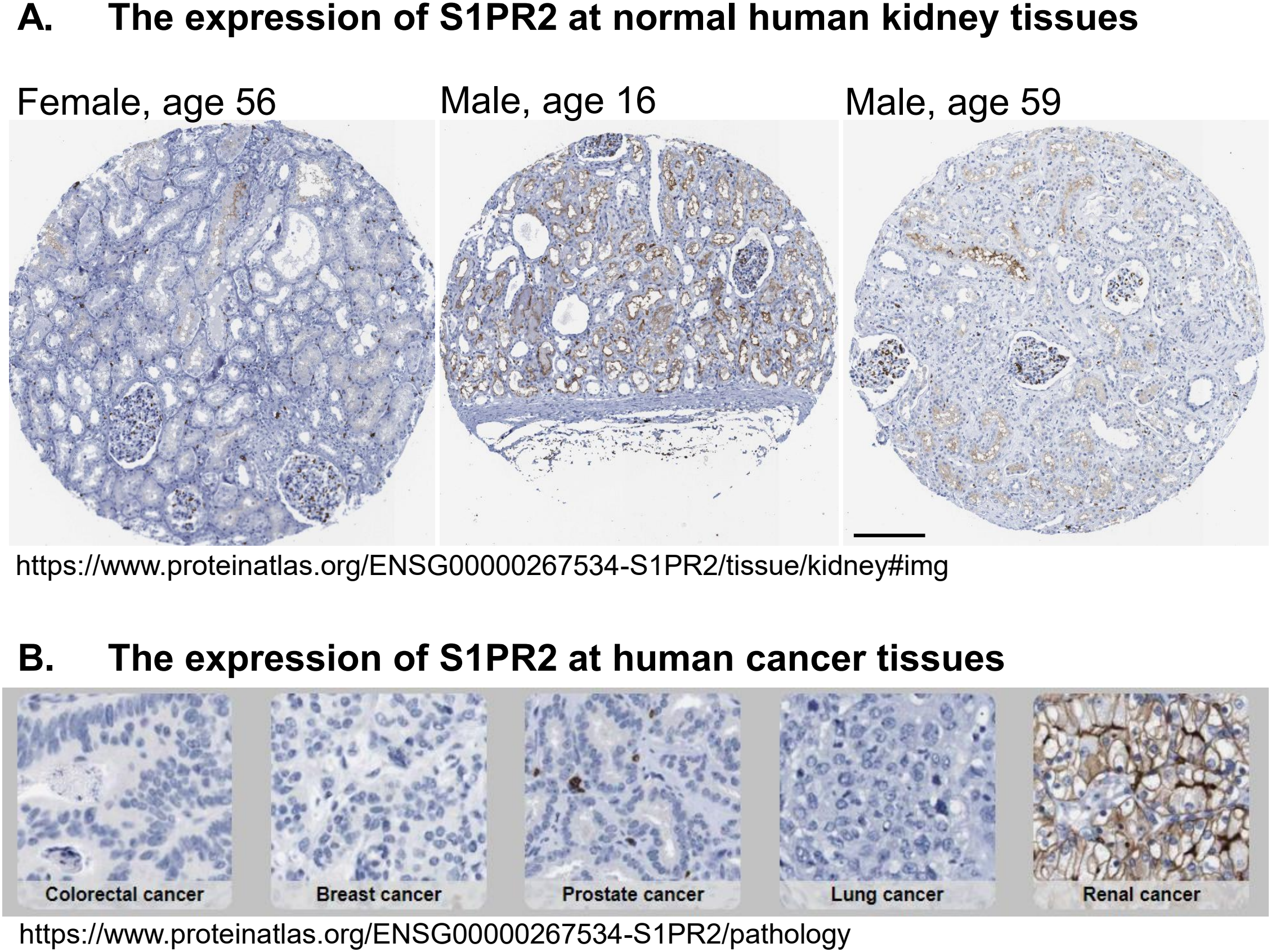
S1PR2 protein expression in normal human kidneys and selected human cancers. Representative immunohistochemistry images from the Human Protein Atlas (gene identifier ENSG00000267534). (A) Normal kidney tissue cores from three individuals (56-year-old woman, 16-year-old boy, and 59-year-old man). (B) Colorectal, breast, prostate, lung, and renal cancer tissues. Brown staining indicates S1PR2 immunoreactivity. Source: Human Protein Atlas (proteinatlas.org/ENSG00000267534-S1PR2/tissue/kidney and proteinatlas.org/ENSG00000267534-S1PR2/pathology).

**Supplemental Figure 2.**
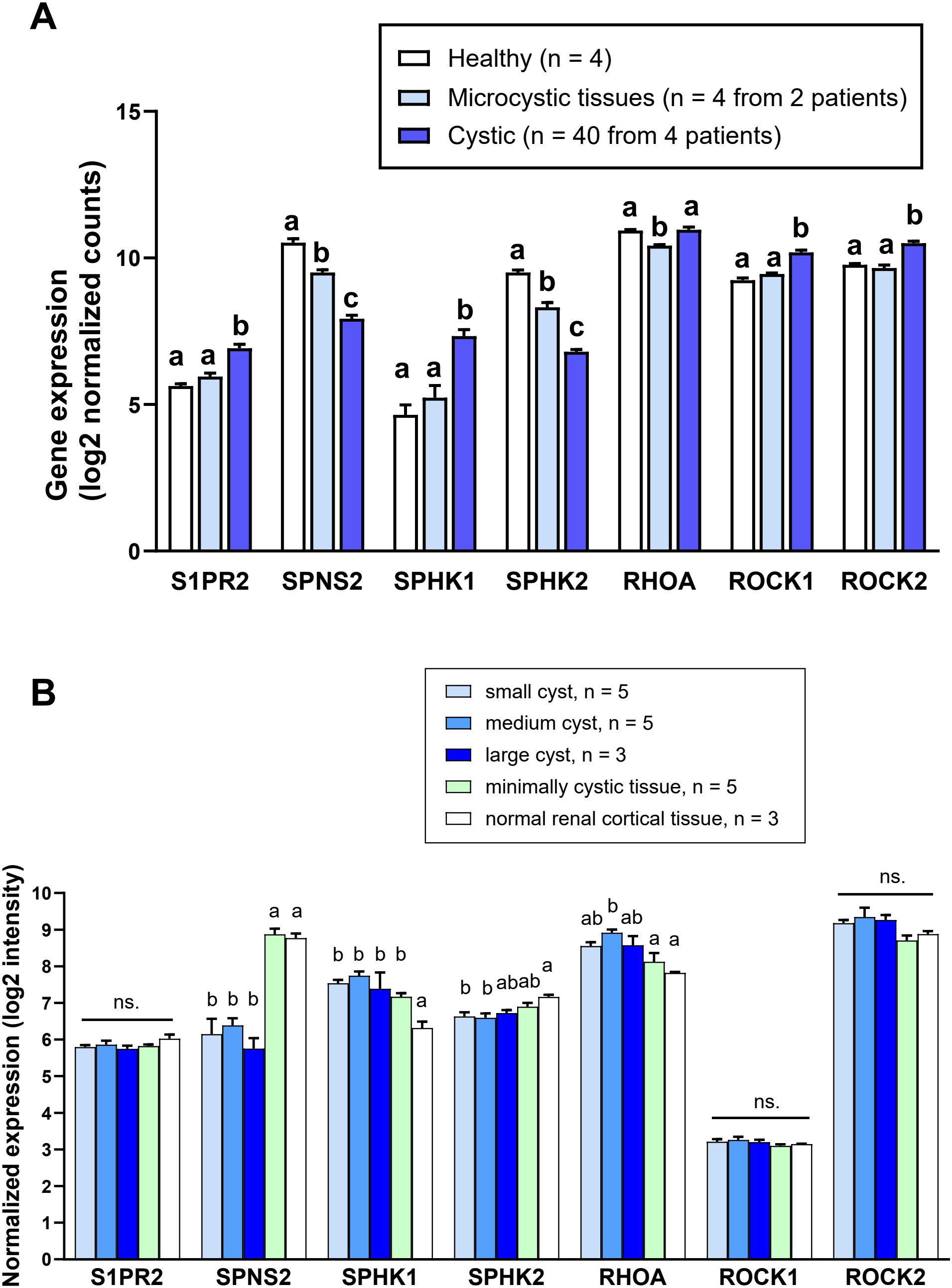
Differential expression of S1P metabolism and S1PR2-associated signaling genes in human ADPKD kidneys. Reanalysis of two publicly available Gene Expression Omnibus datasets. (A) RNA sequencing dataset GSE289843: log₂-normalized transcript counts in healthy kidney tissue (n=4), microcystic tissue (n=4 samples from two patients), and cystic tissue (n=40 samples from four patients). Welch ANOVA was used for *S1PR2*, *SPNS2*, *SPHK1*, *SPHK2*, *ROCK1*, and *ROCK2*; a Kruskal–Wallis test was used for *RHOA*. (B) Microarray dataset GSE7869: log₂-normalized signal intensities in small cysts (n=5), medium cysts (n=5), large cysts (n=3), minimally cystic tissue (n=5), and noncancerous renal cortical tissue (n=3). ADPKD specimens were obtained from five PKD1 polycystic kidneys; control specimens were obtained from three nephrectomies for isolated renal cell carcinoma. Welch ANOVA was used for *S1PR2* and *SPHK2*; one-way ANOVA for *SPNS2*, *SPHK1*, and *RHOA*; and Kruskal–Wallis tests for *ROCK1* and *ROCK2*. Bars indicate mean±SEM. Groups with no letter in common differ significantly (*P*<0.05); ns, not significant.

